# Expanding a Series of *GBA1* Isogenic iPSC Lines via Adenine Base Editing

**DOI:** 10.64898/2026.12.15.774213

**Authors:** Chase Chen, Charis Ma, Tiffany Chen, Jens Lichtenberg, Yanping Zhu, David Vocadlo, Ellen Sidransky, Yu Chen

## Abstract

Parkinson disease (PD) risk has been associated with *GBA1* variants spanning a wide spectrum of severity, yet how each *GBA1* variant shapes pathophysiology in disease-relevant cell types remains unclear. To investigate this, we used an adenine base editor to introduce the L444P variant into a wild type (WT) iPSC line that we previously reverted from an iPSC line reprogrammed from a patient with both Gaucher disease (GD, *GBA1*: N370S/N370S) and PD, generating both heterozygous and homozygous L444P lines. We characterized iNeurons differentiated from this expanded panel of isogenic iPSC lines (WT, N370S/N370S, L444P/WT, L444P/L444P, and knockout (KO)) and found that glucocerebrosidase (GCase) levels decreased progressively across this series, while GCase lipid substrates glucosylceramide and glucosylsphingosine accumulated incrementally. Besides different levels of lipid substrate accumulation, we also observed distinct subcellular localizations and glycosylation patterns of GCase in N370S/N370S and L444P/L444P neurons.

## Introduction

The *GBA1* gene encodes the lysosomal hydrolase β-glucocerebrosidase (GCase), responsible for breaking down the glycosphingolipids glucosylceramide (GlcCer) and glucosylsphingosine (GlcSph). Homozygous and compound heterozygous *GBA1* variants cause the rare lysosomal storage disorder Gaucher disease (GD), which is defined by the accumulation of GlcCer-loaded macrophages in visceral organs and bone marrow stromal cells, manifesting with variable symptomatology, typically hepatosplenomegaly, anemia, thrombocytopenia, and bone involvement (1). Two variants, N370S (p.N409S) and L444P (p.L483P), together make up approximately 60-70% of the *GBA1* variants identified across GD patient cohorts (2, 3). These two variants differ markedly in their impact on GCase folding and catalytic function, with N370S generally regarded as a mild variant and L444P as a severe one (4, 5). Structurally, N370S arises from an asparagine-to-serine substitution at residue 370 within the catalytic TIM-barrel domain (6). Although it does not directly contact the active site, this substitution alters hydrogen-bonding patterns and induces subtle conformational shifts that destabilize the protein. The result is a misfolded but partially functional enzyme, one that retains some residual activity and can still traffic, at least partially, to the lysosome (5, 7). L444P, in contrast, stems from a leucine-to-proline change at residue 444 in the immunoglobulin-like domain (6). Because proline disrupts helical structure, this substitution causes more severe misfolding, substantial loss of enzymatic activity, extensive retention in the endoplasmic reticulum, and premature degradation through unfolded protein responses (5, 7-9). Clinically, these molecular differences track with distinct disease patterns(10, 11). N370S is most often linked to non-neuronopathic type 1 GD, and L444P is associated with the neuronopathic forms of GD (types 2 and 3).

While biallelic *GBA1* variants cause GD, heterozygous variants constitute the most common genetic risk factor for PD and DLB (3, 12). *GBA1* variants are present in up to 5% of PD cases, with this figure increasing to 15% to 20% in PD patients of Ashkenazi Jewish origin (13). *GBA1* variants exhibit incomplete penetrance for PD, with age specific PD risk estimates of 1.5% to 4.7% at age 60 years and 7.7% to 9.1% at age 80 years for variant carriers (14-16). Each specific *GBA1* variant has a different level of PD pathogenicity with severity determined by its phenotype in homozygous GD patients (17, 18). Severe *GBA1* variants (L444P, 84GG, IVS2 + 1, etc.) and mild variants (eg, N370S) increase the risk of PD phenoconversion by ∼9- to 10- and 4-fold, respectively (19). Notably, there are also *GBA1* variants that do not cause GD but are associated with increased risk for PD. p.E326K and p.T369M are two coding variants of this category, with odds ratios (OR) for PD ranging between ∼1 and ∼6 (17); and rs3115534-G is a non-coding variant in the group, with an OR of ∼1.5 (20).

To investigate the pathogenicity associated with different *GBA1* variants for PD, we expanded our panel of HT809 *GBA1* isogenic iPSC lines by introducing the L444P variant into the wild-type (WT) iPSC line that we previously reverted from the HT809 N370S homozygous line. Across WT, N370S/N370S, L444P/L444P, and knockout (KO) neurons, GCase levels decreased progressively and GlcCer and GlcSph accumulated incrementally, while N370S and L444P GCase demonstrated distinct localization and glycosylation pattern.

## Results

### Base editing strategy to introduce the GBA1 L444P variant into a WT allele

We previously reprogrammed the iPSC line HT809 from a patient with both GD (*GBA1*: N370S/N370S) and PD and generated isogenic derivatives including a *GBA1* KO and a reverted WT iPSC line (21). To further expand this panel and assess the effects of both monoallelic and biallelic L444P variants (also known as c.1448T>C) within the same *GBA1*-PD penetrant genetic background, we introduced the L444P variant into the reverted WT line, generating both L444P heterozygous (WT/L444P) and homozygous (L444P/ L444P) iPSC lines.

Because the L444P variant arises from a single nucleotide substitution (c.1448T>C), we decided to introduce it into the WT allele using adenine base editing (ABE) (22) to modify the complementary strand. A major challenge facing specific *GBA1* editing is the presence of its highly homologous pseudogene *GBAP1*, which shares 96% sequence homology across the coding regions and up to 98% between intron 8 and the 3’-UTR (Fig. 1A) (23). Particularly, *GBA1* c.1448T is the only base pair mismatch between *GBA1* and *GBAP1* (Fig. 1B). We designed two single-guide RNAs (sgRNAs) to target ABE to c.1448T: sgRNA1 (5’-gtccaggtcgttcttctgac-3’) and sgRNA2 (5’-ctgcgtccaggtcgttcttc-3’), and both positioned the target adenine within the ABE editing window (base-pair 10-17 relative to the protospacer, with the PAM at positions 1-3) (Fig. 1C). Because there is only one base pair mismatch between the *GBA1* target site and the potential *GBAP1* off-target site, both sgRNA designs will target ABE to *GBA1* and *GBAP1*. However, ABE will be effective only at the *GBA1* target site, because *GBAP1* lacks an adenine within the ABE editing window (Fig. 1C). Additionally, within the ABE editing window *GBA1* contains only the targeted adenine, minimizing the chance of bystander editing (Fig. 1C). sgRNA1 was designed with a NGG PAM and was paired with ABEmax (22), and sgRNA2, with a TGA PAM, was used together with ABEmax (SpG) (24), an engineered Streptococcus pyogenes Cas9 variant (SpCas9) that recognizes an expanded 5’-NGN-3’ PAM sequence. We used the BE-Hive machine learning model (https://www.crisprbehive.design/) to predict editing efficiency and off-target activities for both sgRNAs. sgRNA1 is predicted to have an editing efficiency of 98.5% and a minimal off-target activity (0.1% at C18, C12, and A25), whereas sgRNA2 an editing efficiency of 89.2% and a higher off-target activity (3.3% at C14, 2%, at A21, and 0.7% at C13) (Fig. 1D).

**Figure 1.**
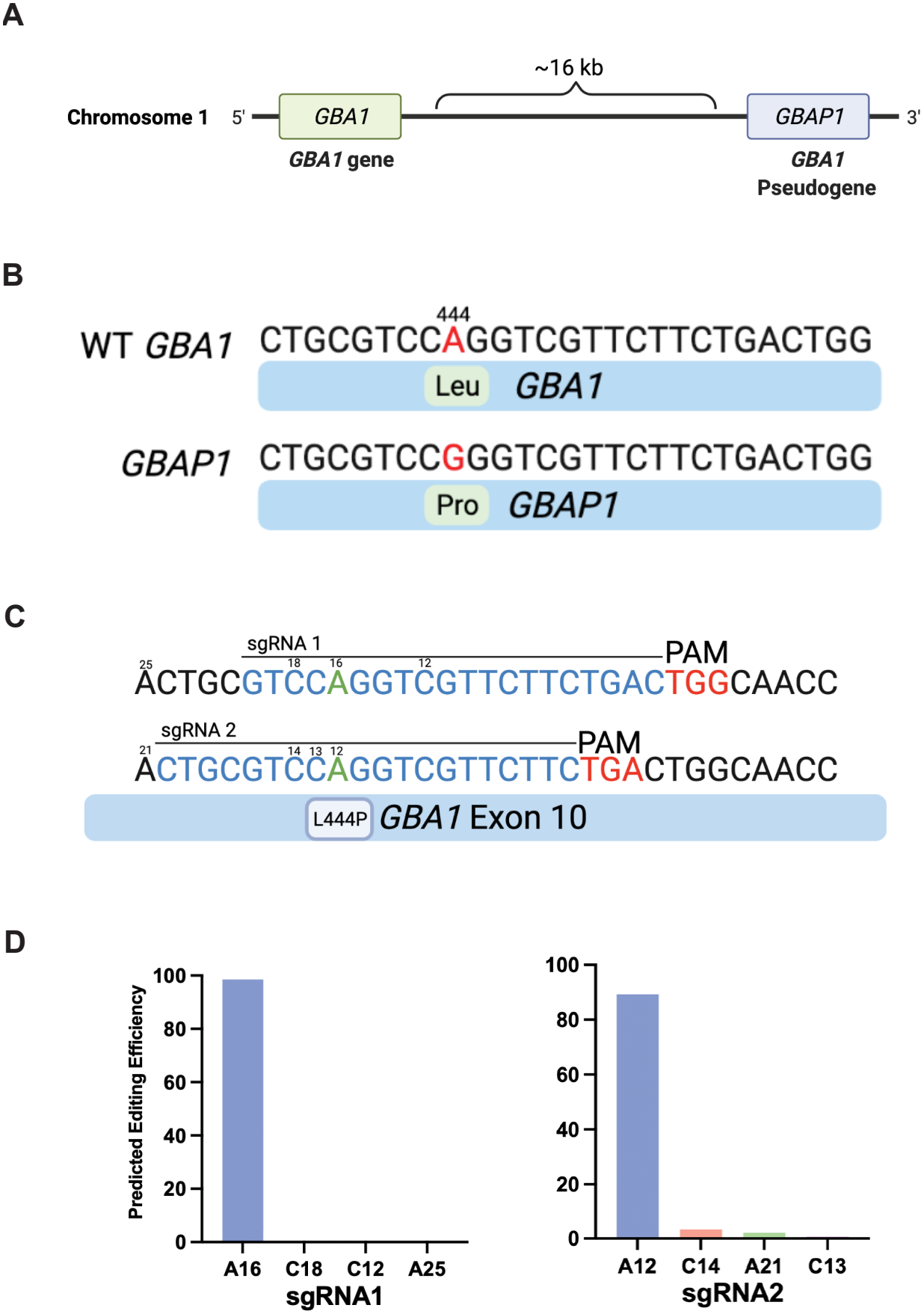
Base editing strategy to introduce the GCase variant L444P. A. Genetic organization of *GBA1* and *GBAP1*. B. Sequence alignment of *GBA1* and *GBAP1*. C. Single-guide RNA designs targeting ABE to *GBA1*. D. Editing efficiencies predicted by the BE-Hive machine learning model.

### Evaluation of ABE efficiency in H4 cells

To determine which of the two sgRNAs yields superior editing efficiency in cells, we first evaluated both in H4 cells, a human neuroglioma cell line. Following nucleofection with plasmids encoding ABEs and the sgRNAs, transfected cells were enriched by fluorescence-activated cell sorting (FACS) for EGFP+ cells (Fig. 2A). Editing efficiency was assessed in the pooled EGFP+ cells using both the restriction fragment length polymorphism (RFLP) assay and Sanger sequencing. In the RFLP assay, we amplified a 366-bp fragment flanking the L444P variant using PCR and digested the amplicons with *Bst*NI. In the WT allele, *Bst*NI recognizes its restriction site (5’-CCWGG-3’, W=A or T) in the amplicon, generating two shorter fragments (∼200 bp each) after cleavage. The L444P variant abolishes this restriction site, rendering the amplicons resistant to *Bst*NI digestion. Therefore, amplicon resistance to *Bst*NI cleavage indicates successful conversion from a WT to an L444P allele. Amplicons from sgRNA2-transfected cells were efficiently cleaved by *Bst*NI, whereas a substantial fraction of the amplicons from sgRNA1-transfected cells were resistant (Fig. 2B), indicating higher editing efficiency with sgRNA1. When we sequenced the amplicons using Sanger sequencing, it was evident that chromatograms from sgRNA1-transfected cells displayed overlapping adenine and guanine peaks at the target site, whereas those from sgRNA2-transfected cells showed predominantly the WT adenine signal (Fig. S1A).

**Figure 2.**
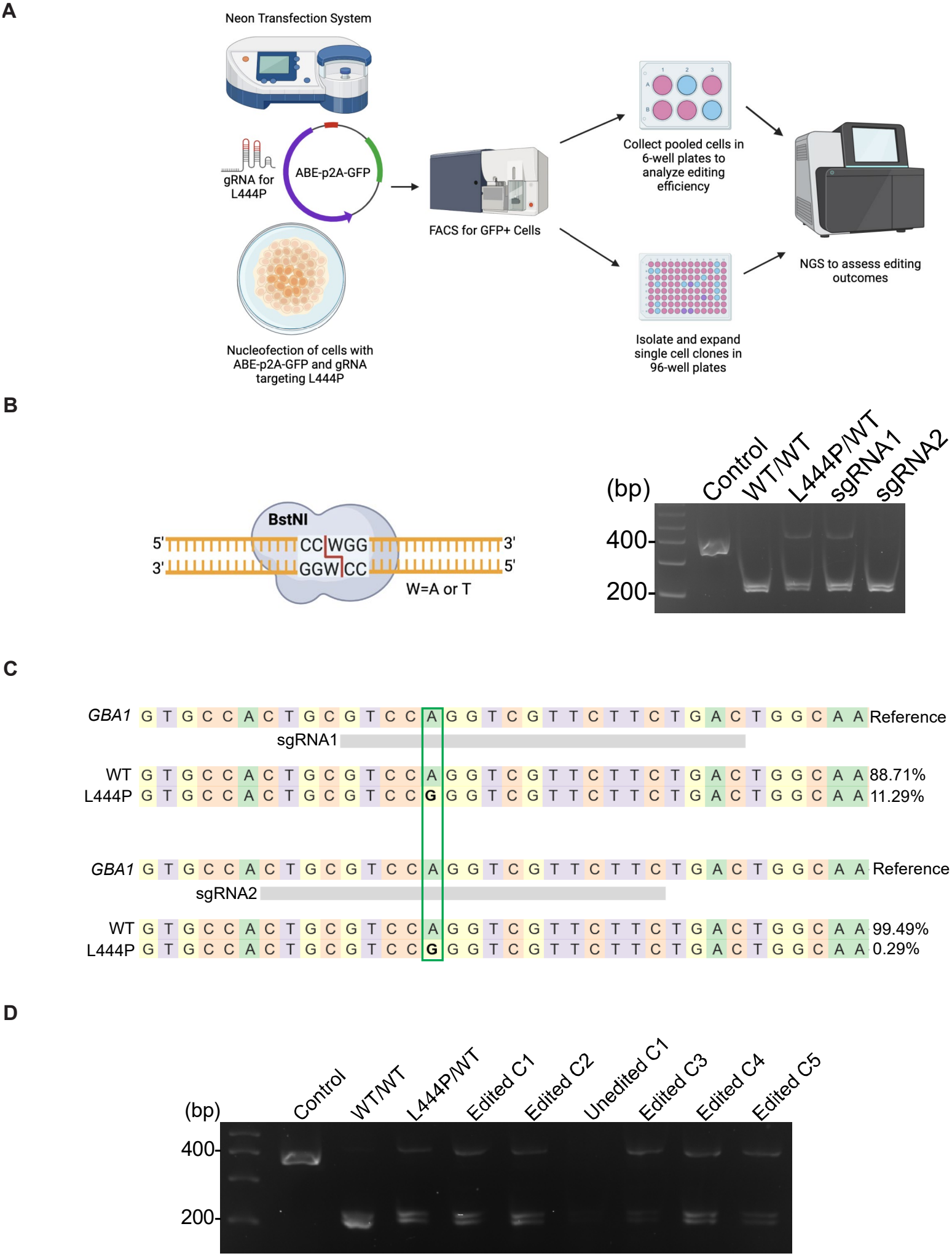
ABE efficiency in H4 cells. A. Workflow to evaluate ABE efficiency in H4 cells. B. ABE efficiency evaluated by the restriction fragment length polymorphism (RFLP) assay. C. ABE efficiency evaluated by next-generation sequencing (NGS)-based amplicon sequencing. D. ABE efficiency evaluated by analyzing single-cell clones using the RFLP assay.

To determine ABE editing efficiency more quantitatively, we performed next-generation sequencing (NGS)-based amplicon sequencing. Analysis of the reads using CRISPResso2 (25) showed that, with ABEmax and sgRNA1, 13.68% of total reads contained edits and 11.29% matched the desired L444P sequence (Fig. 2C). Thus, the accuracy of the L444P edit with sgRNA1 was 88.6% (Fig. 2C). In contrast, ABEmax (SpG) together with sgRNA2 exhibited substantially lower efficiency, with only 3.51% of reads showing any modification and 0.29% containing the L444P mutation (Fig. 2C). Based on these results, we selected ABEmax and sgRNA1 to introduce the L444P variant into H4 cells and screened a total of 12 single-cell clones. The H4 neuroglioma cell line is hypertriploid, with a modal chromosome number of 73 (range 68-73). Of 12 clones analyzed, 6 were unedited, whereas 6 were successfully edited, as demonstrated by amplicon resistance to *BstN*I digestion (Fig. 2D) and confirmed by Sanger sequencing (Fig. S1B). These results confirm that ABEmax and sgRNA1 can effectively introduce the L444P variant into H4 cells.

### Introducing the L444P variant into the patient-derived iPSC line HT809

After transfecting HT809 WT iPSCs with ABEmax and sgRNA1, we first evaluated editing efficiency using amplicon sequencing and it showed that 5.76% of total reads contained edits, and 2.19% harbored the L444P variant, corresponding to a correct editing rate of 38.02% (Fig. 3A). Following single-cell cloning, we identified one L444P heterozygous clone (L444P/WT) after screening a total of 36 iPSC clones (Fig. 3B,C). We expanded the L444P/WT line and transfected it again with ABEmax and sgRNA1 and obtained a homozygous L444P iPSC line (L444P/L444P) (Fig. 3B,C).

**Figure 3.**
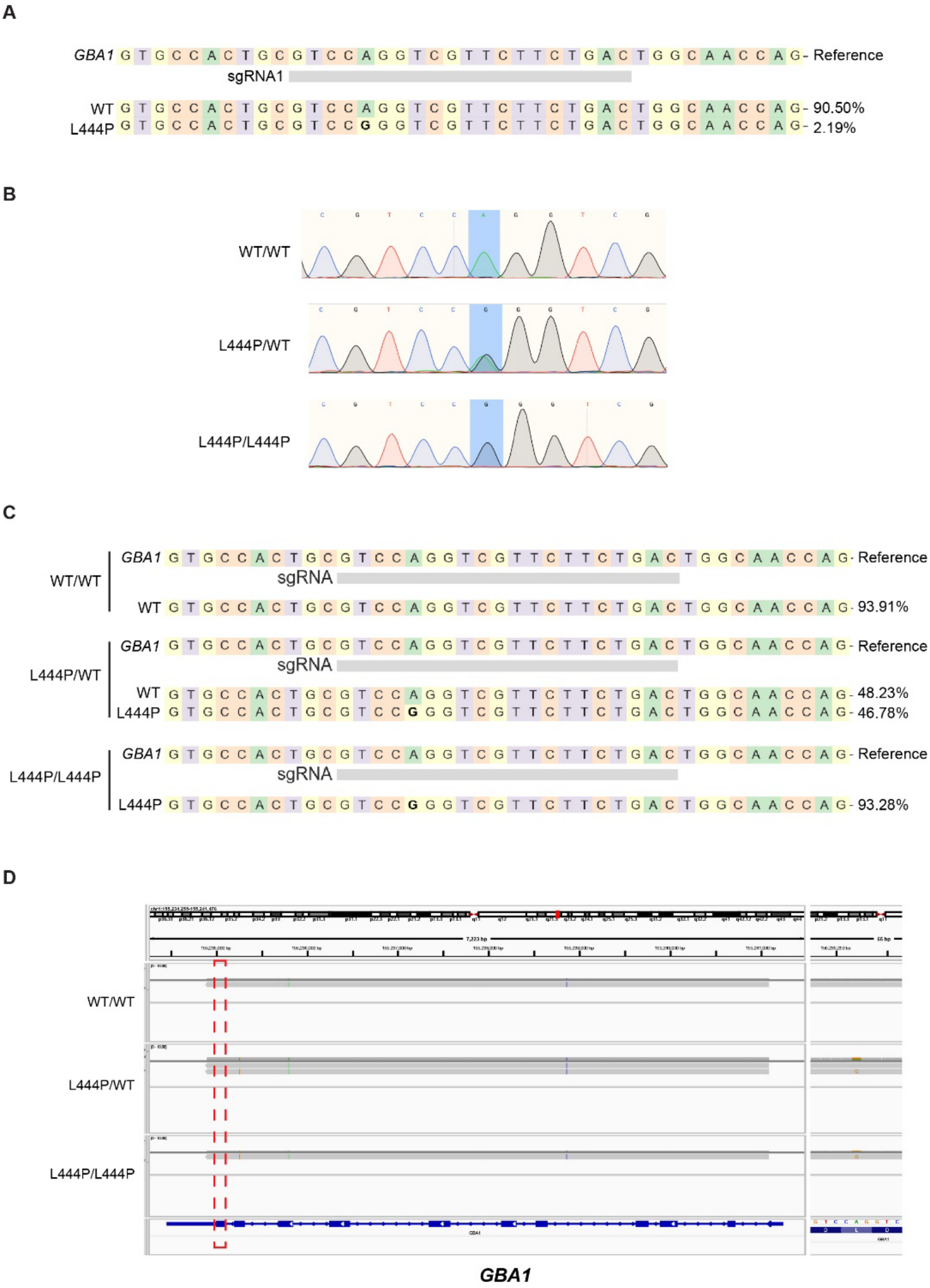
Engineering the L444P variant into HT809 WT line. A. ABE efficiency in iPSCs evaluated by next-generation sequencing (NGS)-based amplicon sequencing. B. Sanger sequencing results for the WT/WT, L444P/WT and L444P/L444P iPSC lines. C. NGS amplicon sequencing results for the WT/WT, L444P/WT and L444P/L444P iPSC lines. D. PacBio long-read sequencing of the full-length *GBA1* in the WT/WT, L444P/WT and L444P/L444P iPSC lines.

After confirming their normal karyotypes (Fig. S2), we sequenced the whole genome sequence of the L444P/WT and L444P/L444P iPSC lines at >30x coverage. Restricting analysis to variants with a gnomAD allele frequency of <0.001 and a CADD phred score of >30, we identified no unintended variants in either line (Fig. S4A, L444P/WT and L444P/L444P), demonstrating the high specificity of our *GBA1* editing approach. Because our WGS was based on Illumina short-read sequencing and had reduced read depth and mapping quality at the *GBA1* and *GBAP1* locus (23), we further amplified full-length *GBA1* and *GBAP1* from the two lines and sequenced both using PacBio HiFi long-read amplicon sequencing. Alignment of demultiplexed long reads to *GBA1* and *GBAP1* confirmed no unintended modifications in either locus in the L444P/WT or L444P/L444P line (Fig. 3D and S4B).

### Characterization of HT809 isogenic iNeurons

To characterize GCase biology in neurons, we transfected HT809 isogenic iPSC lines with a plasmid to express neurogenin-2 (NGN2) under a doxycycline-inducible promoter and differentiated them into iNeurons following a previously established protocol (26). Western blot analysis of HT809 isogenic iPSCs and iNeurons revealed a dose-dependent reduction of GCase protein levels by the L444P allele (Fig. 4A). Immunofluorescence staining of GCase and TMEM192 in iNeurons revealed distinct localization patterns of GCase in N370S and L444P iNeurons: while WT and N370S GCase localized to lysosomes, no GCase staining was detected in L444P/L444P or KO iNeurons (Fig. 4B). When lysosomal GCase activity was measured using LysoFQ-GBA (27) in a high-content imaging assay, L444P/L444P iNeurons showed a greater reduction in lysosomal GCase activity than N370S/N370S iNeurons (Fig. 4C).

**Figure 4.**
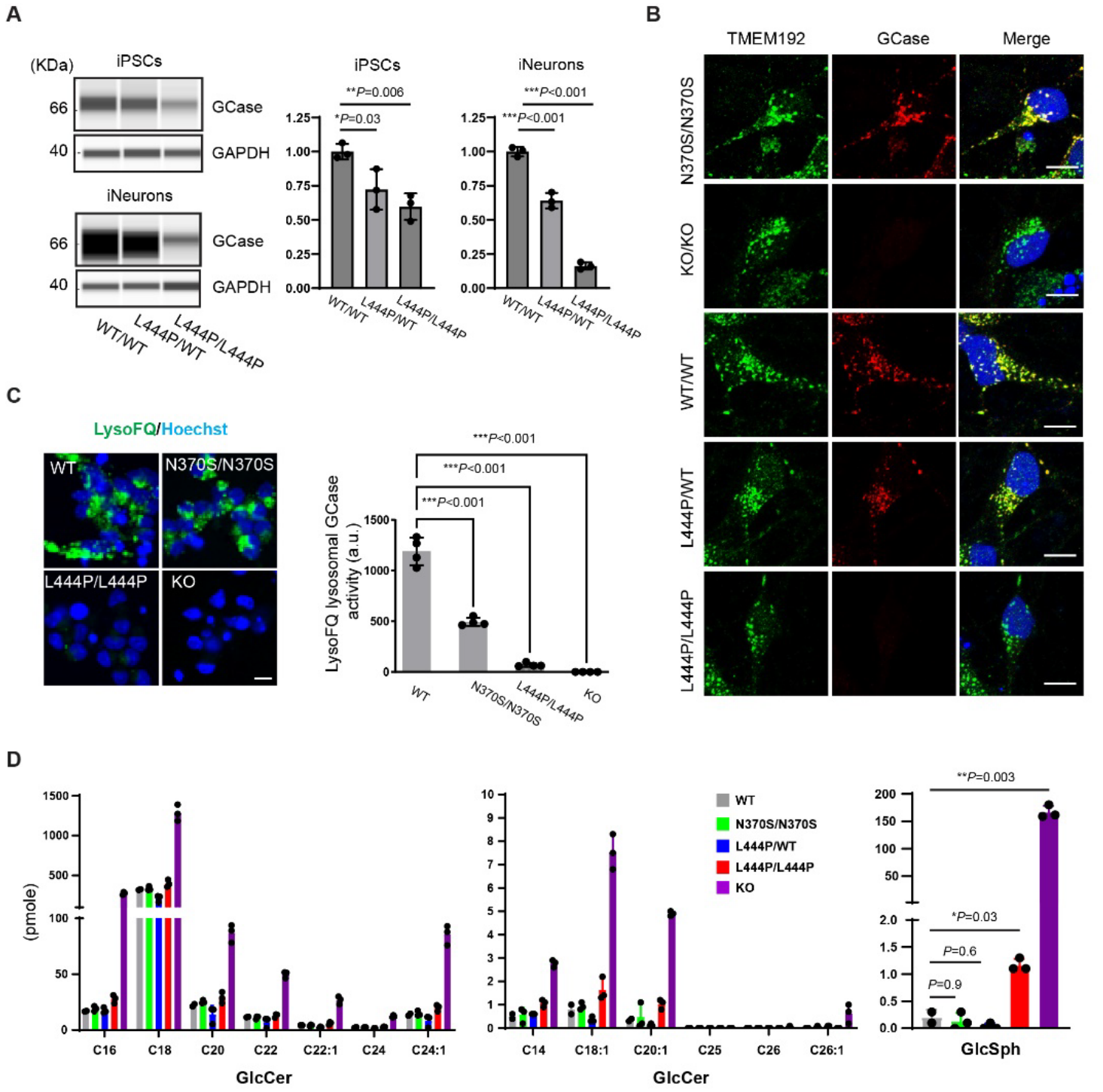
Characterization of HT809 L444P/WT and L444P/L444P iNeurons. A. GCase protein levels in L444P/WT and L444P/L44P iPSCs and iNeurons (mean ± SD, *n*=3 technical replicates of iPSCs and iNeurons. One-way ANOVA). B. Immunofluorescence staining of GCase and TMEM192 in iNeurons. C. Lysosomal GCase activities measured using LysoFQ in iNeurons (mean ± SD, *n*=4 technic replicates of iNeurons. One-way ANOVA). D. GlcCer and GlcSph quantification by SFC-MS/MS in iNeurons. Cells counts were used for data normalization (mean ± SD, *n*=3 independent biological replicates of iNeurons. One-way ANOVA).

Quantification of GlcCer and GlcSph by supercritical fluid chromatography coupled with tandem mass spectrometry (SFC-MS/MS), a method capable of resolving glucosyl and galactosyl isomers, showed that C18-GlcCer was the predominant GlcCer species in iNeurons (Fig. 4D). Nearly all GlcCer species rose sharply in KO iNeurons, except for C25-, C26-, and C26:1-GlcCer, which stayed below the detection limit. In contrast to the KO line, N370S/N370S and L444P/L444P iNeurons showed little change in GlcCer levels. GlcSph levels aligned more closely with the severity of each variant: L444P/L444P iNeurons showed roughly a 4-fold increase, while KO iNeurons showed a striking ∼800-fold increase. N370S/N370S and L444P/WT iNeurons, however, showed no meaningful change in GlcSph levels (Fig. 4D).

## Discussion

In this study, we expanded our isogenic *GBA1* iPSC allelic series by introducing the L444P variant into a reverted WT line using adenine base editing, generating heterozygous and homozygous L444P iPSC lines within the same genetic background. By differentiating these lines iNeurons, we were able to directly compare the molecular consequences of three *GBA1* variants of graded severity — N370S, L444P, and null — in disease-relevant cell types. Our findings reveal that GCase deficiency drives both shared pathological consequences and variant-specific molecular signatures, with implications for understanding the heterogeneity of *GBA1*-associated PD.

A key strength of our experimental design is the use of isogenic iPSC lines that differ only at the *GBA1* locus, eliminating the confounding effects of genetic background that complicate comparisons across patient-derived lines (28). Across WT, N370S/N370S, L444P/L444P, and KO neurons, GCase protein levels and enzymatic activity decreased progressively, and its lipid substrates GlcCer and GlcSph accumulated incrementally, directly recapitulating the clinical severity spectrum from mild (N370S) to severe (L444P) to null (11). The dose-dependent relationship between allele severity and substrate accumulation observed here is consistent with the known biochemistry of these variants: N370S produces a partially functional enzyme with residual lysosomal activity, L444P causes substantial loss of activity with extensive ER retention, and null variants eliminate GCase protein entirely (5, 8). That these gradations are faithfully reproduced in iPSC-derived neurons validates the fidelity of our differentiation system and the base-editing approach for generating disease-relevant cellular models.

Despite both being missense variants, N370S and L444P GCase demonstrated strikingly distinct subcellular localizations in iNeurons. WT and N370S GCase co-localized with the lysosomal marker TMEM192, whereas L444P GCase was undetectable by immunofluorescence, consistent with extensive ER retention and proteasomal degradation via the unfolded protein response (8). This distinction has important mechanistic implications: the N370S variant, though misfolded, retains sufficient structural integrity to traffic through the secretory pathway and reaches the lysosome, where it can exert residual enzymatic activity (6, 7, 29). In contrast, the helix-breaking L444P substitution imposes a folding defect severe enough to trigger ER quality control, preventing the protein from ever reaching its site of action (6, 7, 29). Together, these data suggest that N370S and L444P drive GCase deficiency through mechanistically distinct routes — impaired function at the lysosome versus failure to reach it — which may differentially engage downstream cellular stress responses.

## Methods

### Gene Editing

Nucleofection of cells was performed using the ThermoFisher Neon Transfection system according to manufacturer’s protocols. 1x10^6^ cells were dissociated and electroporated for two pulses with 5 µg pCMV-T7-ABEmax(7.10)-SpG-P2A-EGFP (Addgene #140002) and 2 µg Alt-R CRISPR-Cas9 sgRNA (IDT DNA) at 1400 V for 2 ms(24). Cells were FACS sorted for EGFP+ cells 24 oursr post-nucleofection and single cell clones were sorted into 96-well plates, while pooled cells were collected in 6-well plates. 72 hours post-nucleofection pooled cells were lysed and genomic DNA was collected to assess editing efficiency.

### Restriction Fragment Length Polymorphism Assay and Sanger Sequencing

Genomic DNA for DNA sequencing and RFLP assay were isolated according to manufacturer’s protocol (kit name). A 1.8 kb fragment of the exon 8 to 11 was first amplified with long-read PCR using primers 8F and 11R. After PCR cleanup (kit name), a 366 bp fragment containing the L444P mutation was amplified using primers CCC01 and CCC02. 1 µg of DNA was incubated with 3 µL of BstNI (NEB) for 60 minutes at 60°C. 8F:5’-TGTGTGCAAGGTCCAGGATCAG-3’; 11R:5’-ACCACCTAGAGGGGAAAGTG; CCC01:5’-GGGCAGAGCCTCTGCAGG-3’; CCC02:5’-GGATCCTTGATGGTAAGAGGC-3’.

### Whole genome sequencing

PCR-free libraries were prepared from 1 µg genomic DNA using the TruSeq® DNA PCR-Free HT Sample Preparation Kit (Illumina). The median insert size was approximately 400 bp. Libraries were tagged with unique dual index DNA barcodes to allow pooling of libraries and to minimize the impact of barcode hopping. Libraries were pooled for sequencing on the NovaSeq 6000 (Illumina) obtaining at least 300 million 151-base read pairs per individual library. NVIDIA Parabricks GATK human_par pipeline was used for variant calling. Paired-end reads that passed standard Illumina quality filters for a sample were aligned in fastq format to the human reference genome sequence hg19 (GRch37) using the bwa-mem v.0.7.15 component of the NVIDIA Parabricks pipeline. The aligned bam file was sorted, and the duplicates marked using MarkDuplicates. After Base Quality Score Recalibration, variant calling was performed by the Haplotype Caller - v4.1.0.0 generating a GVCF with both reference and variant calls.

### Short-read amplicon sequencing

Primer pair EZ-*GBA1*-Exon4-Forward (5’-cagatgtgtccattctccatgtcttc-3’) and EZ-*GBA1*-Exon4-Reverse (5’-ctggaacttctgttctggctgc-3’) was used to generate a 416-bp amplicon from *GBA1* exon 4, and primer pair EZ-*GBAP1*-Exon4-Forward (5’-tgagaccaactttggggtgagg-3’) and EZ-*GBAP1*-Exon4-Reverse (5’-aggcctgaggacatccacag-3’) was used to generate a 424-bp amplicon from *GBAP1* exon 4. Primer pair EZ-*GBA1*-Exon10-Forward (5’-aactactgaggcacttgcagc-3’) and EZ-*GBA1*-Exon10-Reverse (5’-tcgtggtgtagagtgatgtaagcc-3’) was used to generate a 457-bp amplicon from *GBA1* exon 10. Purified amplicons were sequenced by Genewiz using the Amplicon-EZ service to generate ∼50K reads per sample. Reads were analyzed using Crispresso2 (http://crispresso2.pinellolab.org/).

### Targeted PacBio HiFi long-read amplicon sequencing

*GBA1* and *GBAP1* were co-amplified using a pair of primers annealing to shared sequences (PacBio_Forward: 5’-atggagttttcaagtccttccagagag-3’ and PacBio_Reverse: 5’-gtcgctgtaagctcacactgg-3’), generating a 6,236-bp *GBA1* amplicon spanning exons 2-12 and a 4,625-bp *GBAP1* amplicon. The two amplicons were purified together as a single sample for long-read sequencing per iPSC line.

A PacBio library was prepared from 1 µg of amplicon product using the adapter-barcoded workflow of ‘Preparing multiplexed amplicon libraries using SMRTbell® prep kit 3.0’ (Pacific Biosciences). The library was run on one 8M SMRTCell using Sequel II Sequencing Kit 2.0 sequencing reagents.

Sequencing was performed on a Sequel IIe sequencer (Pacific Biosciences) running instrument control software version 11.0.0.144466 with a 30-hour movie collection time and 2-hour pre-extension. Circular consensus sequence (CCS) reads were generated from the initial subread data using the ccs program (version 6.3.0 within PacBio SMRTLink version 11.0.0.146107). The CCS reads were demultiplexed using lima (version 2.5.1/SL v11.0.0.146107) to generate full-length (FL) CCS reads for each sample with the proper 5prime and 3prime barcodes and to remove the barcode primer sequences. Full-length non-chimeric (FLNC) reads were generated from the FL reads using isoseq refine (version 3.5.0/SL v11.0.0.146107) which identifies FL reads with the correct 5prime and 3prime barcode orientation and filters out concatemerized products.

Bamsieve (version 0.2.0 within SMRTLink version 25.1.0.257715) was used to randomly select 2000 FLNC reads from each sample; the downsampled fastq was indexed with samtools (version 1.14) fqidx. Downsampled reads were aligned to GRCh38/hg38 using pbmm2 (version 1.16.0/SL v25.1.0.257715). Consensus sequences were generated from the downsampled reads using pbaa (https://github.com/PacificBiosciences/pbAA, version 1.1.0/SL v25.1.0.257715) cluster. The downsampled reads were aligned against the amplicon target region using pbmm2 and color tags added to the read alignments using pbaa bampaint with the read information from the pbaa cluster step.

### Simple Western Automated Western System (Jess)

DAN and iPSC pellets were lysed in Triton-X buffer (1% Triton X-100, 10% glycerol, 150 mM NaCl, 25 mM HEPES pH 7.4, 1 mM EDTA, 1.5 mM MgCl2) supplemented with one EDTA-free protease inhibitor tablet per 10 mL (Pierce, A32965), by mechanical grinding and three freeze-thaw cycles. After 30 min on ice, lysates were centrifuged at 21,000 × g for 15 minutes at 4ºC. The supernatant was collected as the Triton soluble fraction. The pellets were then solubilized in SDS buffer (2% SDS, 10 mM Tris, pH 7.5). Protein concentration was determined by BCA (ThermoFisher Scientific, 23225) according to manufacturer’s instructions and absorbance values were detected on FlexStation® 3 Multi-Mode Microplate Reader (Molecular Devices).

Comprehensive instructions for Jess (Bio-Techne, 004-650) are provided by the manufacturer. Runs were set up according to instructions in the EZ Standard Pack 1 (Bio-Techne, PS-ST01EZ-8). DTT and biotinylated ladder were each reconstituted in deionized water (40 μl and 20 μl, respectively). Fluorescent 5× Master Mix was prepared with 20 μl of Sample Buffer and 20 μl of the DTT solution. Samples were prepared by combining one-part fluorescent master mix with four parts sample to a final concentration of 1 μg/μl. Samples and a biotinylated ladder were incubated at 95 °C for 5 min. Fluorescence Separation Capillary Cartridges (Bio-Techne, SM-FL001) were loaded according to instructions in the RePlex pack (Bio-Techne, RP-001) with 3 μl sample per well. Primary antibodies were diluted in antibody diluent 2 and normalization was based on total protein or reference gene. Plates were centrifuged at 1,000 × g for 5 min before adding wash buffer, luminol-peroxide mix, and RePlex reagent. Visualization was performed with SW Compass (Simple Western).

### Immunocytochemistry

Neurons were seeded in Geltrex-coated 8-well imaging chambers (Ibidi, 80807-90) at a density of 20,000 cells/cm^2^. Cells were washed once with PBS (pH 7.4), fixed with 4% paraformaldehyde (30 min, RT), and washed with PBS (3 x 5 min). Cells were incubated overnight at 4°C with primary antibody in ICC antibody diluent [PBS containing 0.05% or 0.1% saponin (filtered) and 1% BSA], washed with PBS (3 x 5 min, at least), and incubated for 1 h at RT with secondary antibody in the same antibody diluent, followed by a further PBS wash (3 x 5 min, at least). For nuclear staining, Hoechst 33342 solution (ThermoFisher Scientific, 62249) was diluted in PBS to 5 µg/mL and added during the third wash.

### Fluorescence microscopy

Confocal images were acquired on a Zeiss LSM 880 confocal microscope and a Nikon SoRa Spinning-Disk Confocal Microscope, using a 63x oil objective and a 100x silicon objective.

### GlcCer and GlcSph quantification using supercritical fluid chromatography-tandem mass spectrometry

Lipid extraction and SFC-MS/MS analysis were performed by the Analytical Unit of the Lipidomics Shared Resource at the Medical University of South Carolina (MUSC) Hollings Cancer Center using supercritical fluid chromatography (SFC) separation coupled with tandem mass spectrometry (MS/MS) detection. DANs were pelleted in ice-cold DPBS and rinsed once with 0.15 M NaCl solution (Corning, 46-032-CV) and stored at -80°C prior to analysis. Extracted lipid samples and synthetic standards were processed on a setup comprising a Waters Acquity SFC/UPC2 Chromatography System and TSQ Quantum Access Max Triple Quadrupole Mass Spectrometers (ThermoFisher Scientific) operating in positive MRM mode and employing a gradient elution. Quantitation required the generation of analyte-specific eight-point calibration curves (analyte/internal standard peak area ratio versus analyte concentration), as described previously. Lipid measurements [pmol/total sample] were normalized to levels of inorganic phosphate [nmol] in each sample, as determined by Bligh & Dyer (B&D) re-extraction of an aliquot from the original total sample extract.

### Statistical analysis

Data are expressed as mean ± SD, unless otherwise indicated. *P*-values were determined using GraphPad Prism 10 software. Statistical significance was determined between two groups using unpaired two-tailed t test. For multiple comparisons, one-way analysis of variance test (ANOVA) was used for comparisons. The designations for significance levels are \**p* ≤ 0.05, \*\**p* ≤ 0.01, and \*\*\**p* ≤ 0.001.

## Acknowledgements

We are most grateful to the patient who made this work possible and thank all members of the lab for their contributions and support. We also thank the Advanced Imaging and Analysis Core, directed by Stephen Wincovitch, and the Flow Cytometry Core, directed by Stacie Anderson and Martha Kirby, of the National Human Genome Research Institute for their technical support and guidance. This work also utilized the computational resources of the NIH HPC Biowulf cluster (https://hpc.nih.gov).

