## Supplementary figures for "Expanding a Series of *GBA1* Isogenic iPSC Lines via Adenine Base Editing"

**A**

Sanger sequencing of the transfected H4 cell pools

sgRNA1

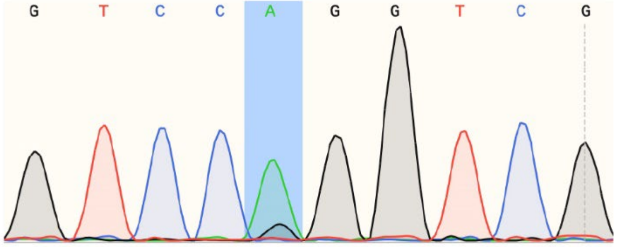


sgRNA2

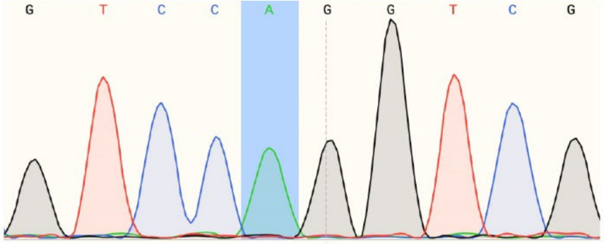


**B**

Sanger sequencing of an edited H4 single-cell clone

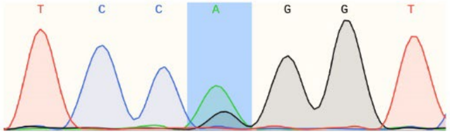


**Figure S1 Sanger sequencing results of edited H4 cells**

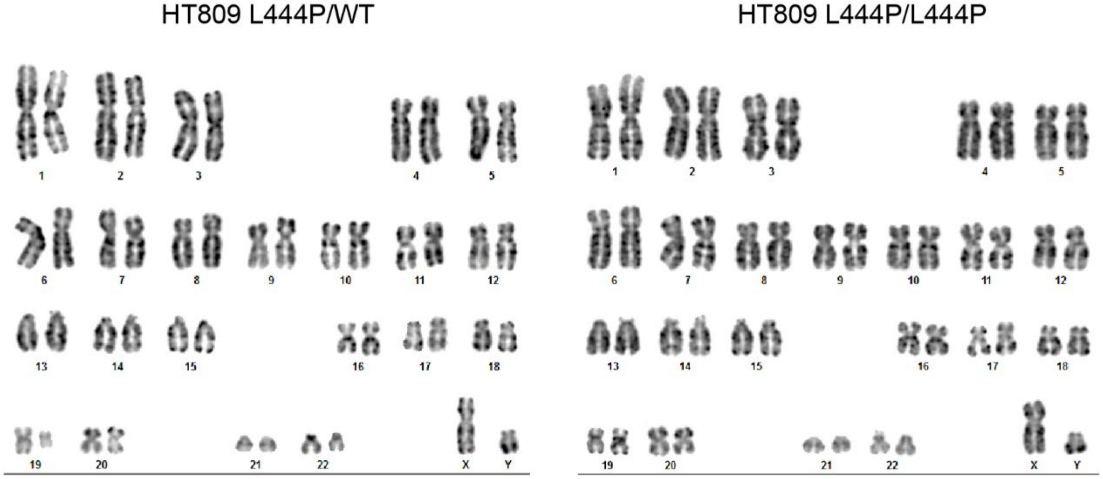


**Figure S2 Normal karyotypes of HT809 L444P/WT and L444P/L444P iPSC lines.**

**A**

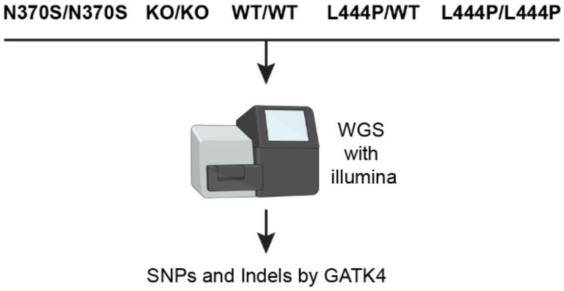


| N370S/N370S | KO | WT/WT | L444P/WT | L444P/L444P |
| --- | --- | --- | --- | --- |
| 155205634 GBA | 155205634 GBA | | 155205043 GBA | 155205043 GBA |
| 171076966 FMO3 | 171076966 FMO3 | 171076966 FMO3 | 171076966 FMO3 | 171076966 FMO3 |
| 171083242 FMO3 | 171083242 FMO3 | 171083242 FMO3 | 171083242 FMO3 | 171083242 FMO3 |
| 179545050 NPHS2 | 179545050 NPHS2 | 179545050 NPHS2 | 179545050 NPHS2 | 179545050 NPHS2 |
| 60720246 BCL11A | 60720246 BCL11A | 60720246 BCL11A | 60720246 BCL11A | 60720246 BCL11A |
| 172305177 DCAF17 | 172305177 DCAF17 | 172305177 DCAF17 | 172305177 DCAF17 | 172305177 DCAF17 |
| 227892720 COL4A4 | 227892720 COL4A4 | 227892720 COL4A4 | 227892720 COL4A4 | 227892720 COL4A4 |
| 151936677 CCDC170 | 151936677 CCDC170 | 151936677 CCDC170 | 151936677 CCDC170 | 151936677 CCDC170 |
| 151948366 CCDC170;ESR1 | 151948366 CCDC170;ESR1 | 151948366 CCDC170;ESR1 | 151948366 CCDC170;ESR1 | 151948366 CCDC170;ESR1 |
| 97367834 FBP1 | 97367834 FBP1 | 97367834 FBP1 | 97367834 FBP1 | 97367834 FBP1 |
| 17298125 NUCB2 | 17298125 NUCB2 | 17298125 NUCB2 | 17298125 NUCB2 | 17298125 NUCB2 |
| 52508989 ATP7B | 52508989 ATP7B | 52508989 ATP7B | 52508989 ATP7B | 52508989 ATP7B |
| 13007458 GCDH | 13007458 GCDH | 13007458 GCDH | 13007458 GCDH | 13007458 GCDH |
| 13010520 GCDH | 13010520 GCDH | 13010520 GCDH | 13010520 GCDH | 13010520 GCDH |
| 13010643 GCDH | 13010643 GCDH | 13010643 GCDH | 13010643 GCDH | 13010643 GCDH |
| 49469087 FTL | 49469087 FTL | 49469087 FTL | 49469087 FTL | 49469087 FTL |
| 15326 NONE;NONE | 15326 NONE;NONE | 15326 NONE;NONE | 15326 NONE;NONE | 15326 NONE;NONE |

**B**

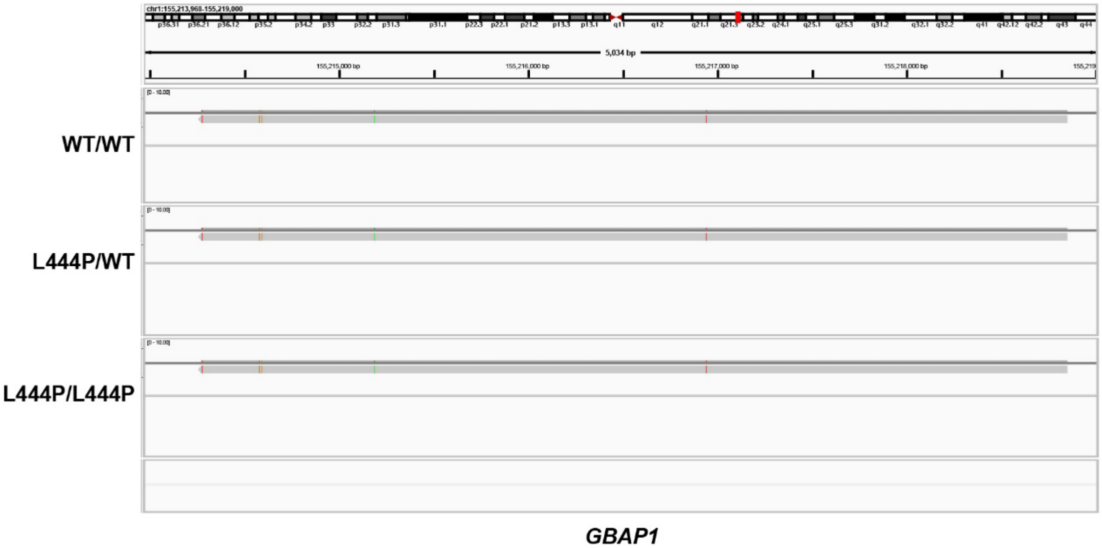


### Figure S3 Short-read whole genome sequencing and targeted PacBio long-read sequencing of GBAP1.

(**A**) Whole genome sequencing of the L444P/WT and L444P/L444P iPSC lines at >30x coverage. Restricting analysis to variants with a gnomAD allele frequency of <0.001 and a CADD phred score of >30, no unintended variant was identified in either line. (**B**) targeted PacBio long-read sequencing of *GBAP1* identified no modification.
